# Irradiance-driven evolution of cryptic coral lineages

**DOI:** 10.64898/2026.12.16.774664

**Authors:** Ally Swank, Hannah E. Aichelman, Annabel M. Hughes, Aden Nagree, Rowan Nelson, Maria Valadez-Ingersoll, Colleen B. Bove, Nicola G. Kriefall, David I. Kline, Sarah W. Davies

## Abstract

A central question in evolutionary biology is how ecological niche partitioning along environmental gradients generates and maintains reproductive isolation in sympatry. Here we show that a presumed single coral species, *Siderastrea siderea*, conceals a cryptic radiation of three genetically diverged lineages that partition the reef along an irradiance gradient. Integrating host population genomics, holobiont profiling, and environmental characterization across a depth gradient in Bocas del Toro, Panamá, we identify a high-irradiance specialist (L1) with higher polyp density, a low-irradiance specialist (L3) with the greatest genetic diversity, and an irradiance-generalist (L2) whose broad irradiance distribution is coupled with flexible algal and bacterial symbiont associations. Pairwise F_ST_ values (0.10 to 0.19) and limited admixture indicate restricted gene flow among lineages. Outlier loci under divergent selection span functionally relevant pathways including light sensing, calcification, lipid metabolism, sperm recognition, and reproductive timing, identifying candidate mechanisms that reinforce reproductive isolation between coexisting lineages. These findings demonstrate that a ubiquitous coral species harbors a cryptic radiation maintained by holobiont evolution and divergent selection, with implications for how we assess coral diversity and responses to environmental change.

## Introduction

Ecological niche differentiation along environmental gradients can promote speciation through specialization. However, species boundaries remain debated and challenging to characterize because some species exhibit wide phenotypic variation with high genetic similarity while others display morphological stasis despite limited gene flow^1–5^. This discrepancy between genotype and phenotype is exemplified by ‘cryptic lineages’, which are genetically distinct but morphologically similar lineages, and their presence challenges our ability to define species boundaries and predict evolutionary responses^6–10^. Cryptic lineages are widespread across taxa and ecosystems, often exhibiting high genetic and ecological divergence^8,11,12^. Uniform analysis of these divergent groups can lead to overestimation of population size, gene flow, and resilience to stress^10,13^. Better understanding how cryptic lineages maintain reproductive isolation is therefore central to resolving how ecological specialization drives and sustains speciation across environmental gradients.

The distributions of cryptic lineages are often structured along environmental gradients, as steep transitions in abiotic conditions such as light, temperature, and nutrient availability generate selective pressures that shape habitat use and physiological tolerance^14–16^. When lineages coexist across these environmental gradients, they often occupy distinct ecological niches^17–19^, supporting classic theory that co-occurring species must partition resources to avoid occupying the same functional niche^20,21^. However, the genomic mechanisms regulating the establishment and maintenance of niche partitioning among lineages with subtle morphological distinction are poorly resolved. Sympatric cryptic lineages therefore offer a window into dissecting the genomic mechanisms and niche partitioning that sustain reproductive isolation without geographical barriers^17,22–25^.

For species with obligate symbioses, complex partner associations can either constrain or expand the geographic and environmental boundaries of an organism^26,27^. Corals and their microbial partners form a functional entity known as a holobiont. Holobiont composition can shift in response to environmental gradients in ways that confer distinct fitness traits and expand or constrain the ecological boundaries of the animal host^28,29^. Because corals actively regulate symbiotic associations to shape their microenvironment, variation in symbioses may represent a hidden dimension of cryptic lineage evolution and enable morphologically similar coral lineages to occupy distinct ecological niches while maintaining reproductive isolation^30–32^.

Previous research has revealed cryptic lineages of *Siderastrea siderea*, a stress-tolerant boulder coral of the Tropical Western Atlantic whose broad latitudinal and depth range makes it a compelling system for investigating the environmental drivers of cryptic lineage divergence. In St. Croix, three cryptic lineages are highly associated with depth^16^, and four lineages in the Florida Keys are shallow and deep specialists with unique evolutionary histories^33^. In Bocas del Toro, Panamá, Aichelman et al.^34^ uncovered three cryptic lineages with distinct symbiont communities, thermal tolerances, physiology, and skeletal structures, but their depth distributions and the genomic basis of their divergence had not been examined. Building on this work, we integrated host population genomics, algal and bacterial community profiling, and *in situ* measurements of irradiance, depth, and temperature across four sites Almirante Bay in Bocas del Toro Panamá, where high riverine input reduces water clarity and compresses depth zonation^35^, intensifying depth-associated selection over short distances. We show that three genetically diverged lineages partition along an irradiance gradient as a shallow specialist, a deep specialist, and a generalist whose broad habitat use coincides with flexible symbiotic associations. Outlier loci spanning light-sensing, calcification, and sperm recognition loci identify candidate molecular mechanisms for ecological specialization and the reinforcement of reproductive isolation in sympatry.

## Results

### Population genetics of three reproductively isolated cryptic lineages of Siderastrea siderea

We sampled 188 *Siderastrea siderea* colonies from four reefs in Bocas del Toro, Panamá (HP=Hospital Point, CI=Cristobal Island, PD=Punta Donato, SP=STRI Point; Table S1), genotyped them with 2bRAD sequencing^36^, and integrated published data from Aichelman et al. (2025)^34^ (n=61) to identify cryptic lineages (Figure 1a). Hierarchical clustering of pairwise identity-by-state (IBS) distances recovered three clusters corresponding to previously identified lineages^34^, hereafter lineage 1 (L1; n=90), L2 (n=105), and L3 (n=26) (Figure S1a). The reference genome sample, which was collected in Miami, Florida^37^, clustered with L2 (Figure S1b). Clones were evenly distributed across lineages (L1: 16.7%; L2: 13.3%; L3: 15.4%; Table S2). With clones, technical replicates, and low-quality libraries removed (Table S3, N=204), PCoA separated the three lineages (28.6% variance on PC1 and PC2; Figure 1b; p<0.001). ADMIXTURE supported K=3, and a single HP individual with mixed ancestry (77.2% L1 and 22.8% L2; Figure 1a) was excluded, after which all samples had >90% ancestry from one lineage (final N=203: L1: 82; L2: 97; and L3: 24; Figure S1c). Relatedness within lineages was minimal, but L3 was lower relative to L1 and L2 (Rab for L1=0.010, L2=0.012, L3=0.001; p<0.001) and no siblings were detected for any lineage (Figure S2; Supplementary File 1). L1 exhibited higher mean inbreeding (0.080) than L2 (0.068; p=0.001) and L3 (0.067; p=0.012), but inbreeding was similar between L2 and L3 (p=1.0; Table 1). Global weighted pairwise F_ST_ ranged from 0.1−0.19 (L1 vs L2=0.19; L1 vs L3=0.16; L2 vs L3=0.1), indicating substantial differentiation and restricted gene flow among all three lineages (Figure 1b).

**Figure 1.**
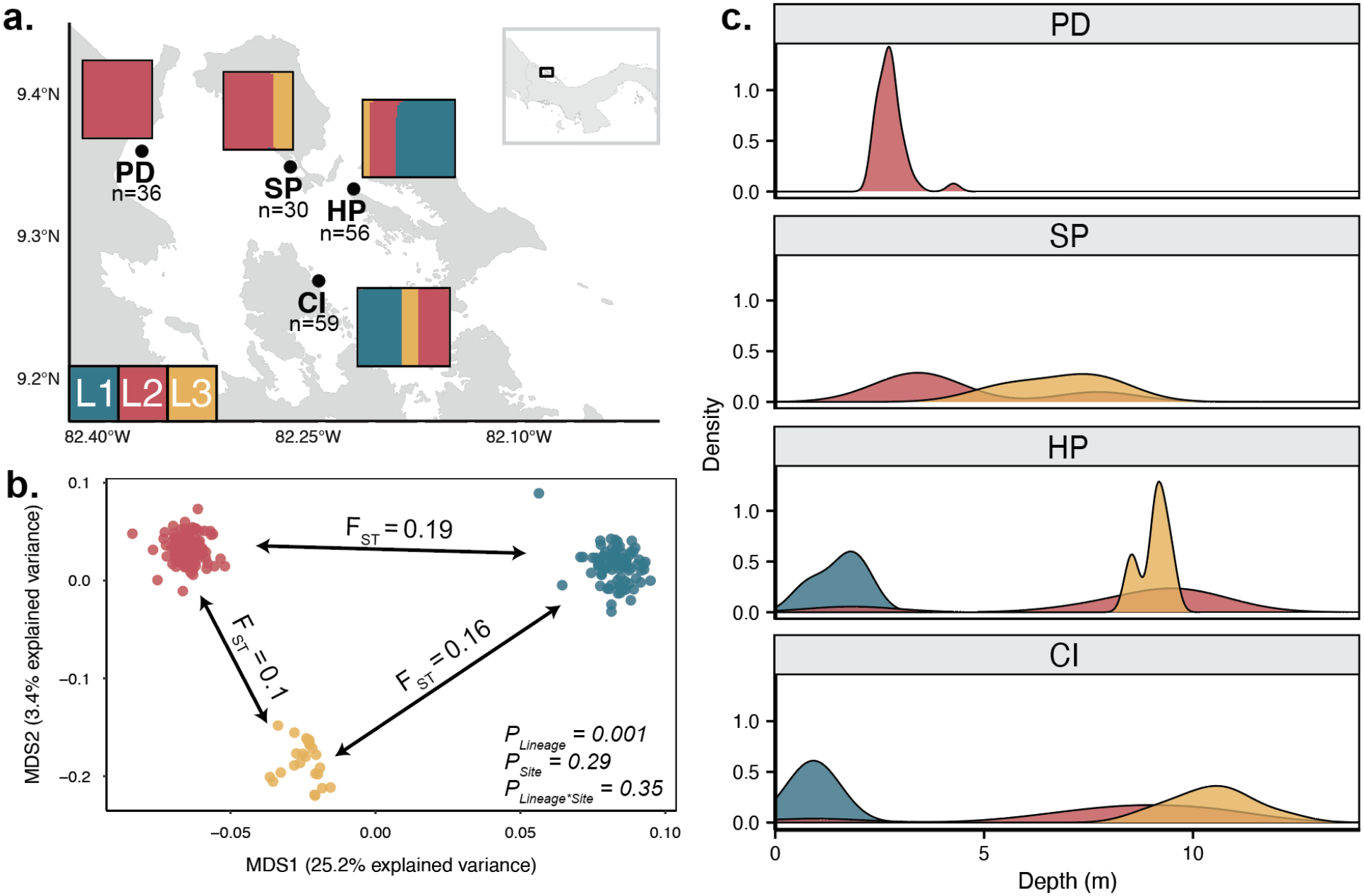
Three divergent cryptic lineages differ in depth distributions. (a) Map of four *S. siderea* collection sites in the Bocas del Toro Reef Complex (BTRC), with inset showing the location within Panamá. Sample sizes after filtering are shown for each site: Punta Donato (PD), STRI Point (SP), Hospital Point (HP), and Cristobal Island (CI). Bars show admixture proportions (K=3) for three lineages at each site and include samples from Aichelman et al. (2025). (b) Principal coordinates analysis (PCoA) of pairwise identity-by-state (IBS) distances, colored by lineage, with arrows indicating pairwise F_ST_ values. (c) Kernel density estimates of depth for each lineage at each site, showing a shallow specialist (L1), a deep specialist (L3) and a depth generalist (L2).

**Table 1.** Ecological and population genetic metrics for cryptic lineages. Median depth and depth range (m), nucleotide diversity (π), effective population size (N_e_), inbreeding coefficient, and expected heterozygosity (H_e_) for each lineage.

| **Lineage** | **Depth Median (m)** | **Depth Range (m)** | ***π*** | **N<sub>e</sub>** | **Inbreeding Coefficient** | **H<sub>e</sub>** |
|---|---|---|---|---|---|---|
| 1 | 0.9 | 0.6-2.4 | 0.0296 | 369,907 | 0.080 | 0.0028 |
| 2 | 3.3 | 0.6-11 | 0.0301 | 375,764 | 0.068 | 0.0031 |
| 3 | 9.1 | 2.7-12.2 | 0.0350 | 437,950 | 0.067 | 0.0034 |

### Light structures cryptic lineage distributions

Among colonies of known depth (n=159), L1 occurred shallower on average than L2 and L3 (6.72m and 8.91m shallower, respectively; p<0.001), and L3 was 2.19m deeper than L2 (p<0.001; Figure 1c; Table 1). L1 was only sampled at shallow depths (<2.5m) at CI and HP, L2 occurred across all sites and depths (0.9–11m), and L3 was sampled deeper at 5.5 to 12.2m at CI, HP, and SP. At PD and SP, where L1 was absent, L2 and L3 occupied shallower depths than at other sites (Figure 1c). Shallow and deep temperature profiles of each site were recorded *in situ* from May 2022 to August 2023 using HOBO temperature loggers. Shallow sites were warmer and more thermally variable than deep sites (p<0.001; Figure S3; Table S4).

To test if lineages were more strongly distributed along depth or light gradients, we measured photosynthetically active radiation (PAR) across the depth range at each site, estimated the diffuse attenuation coefficient (K_d_), and modelled PAR for each colony of known depth (n=159) using clear-sky conditions (E_0_=1,800μmol photons m^−2^s^−1^; Table S5). Lineage distributions were better explained by irradiance (marginal R^2^=0.71; Figure 2a) than by depth alone (marginal R^2^=0.57; Figure S4). K_d_ tended to be highest at the most inshore site (PD), but differences among sites were not significant (p=0.187; Figure S5). L1 was a high-irradiance specialist, L2 occupied intermediate irradiance, and L3 was restricted to low irradiance (Figure 2a).

**Figure 2.**
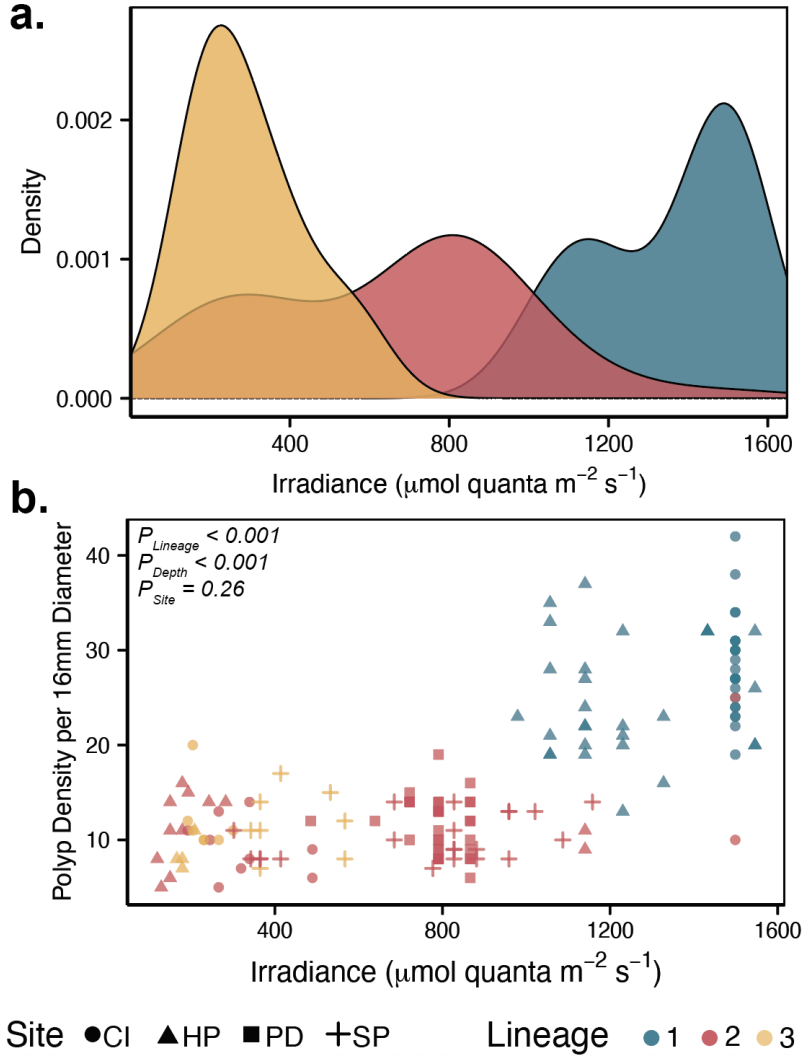
Lineages differ in light habitat and polyp density. (a) Kernel density estimates of lineage distributions across a modeled irradiance gradient (PAR) derived from *in situ* K_d_ estimates. (b) Polyp density per 16mm diameter area (N=149) increases with modeled irradiance and differs among lineages. Points are colonies colored by lineage, with shapes indicating sites.

Polyp density (number of polyps per 16mm circle; N=149 colonies; Figure S6) increased weakly with irradiance (PAR; z=1.96, p=0.050; Figure 2b), but this pattern was driven by lineage: L1 had higher densities than L2 (z=2.64, p=0.008) and L3 (z=1.98, p=0.048), while L2 and L3 did not differ and no PAR × lineage interaction was detected. L2 maintained lower polyp densities than L1 even at similar irradiance (Figure 2b).

### Lineages host distinct algal and bacterial symbiont communities

We profiled Symbiodiniaceae (ITS2; n=135) and bacterial (16S rRNA; n=147) communities. ITS2 analysis identified 38 Symbiodiniaceae Defining Intragenomic Variants (DIVs), including types matching *Cladocopium* (C1, C3), *Durusdinium* (D1), *Breviolum* (B1, B5, B19), and *Symbiodinium* (A3, A4z) (Figure 3a; Figure S7). Host lineage improved model fit relative to a null model (lineage with site as a random effect: AIC*_Lineage|Site_*=693.31 vs. AIC*_Null_*=696.80, p=0.007). Most colonies were dominated by C1 (L1=77%, L2=68%, L3=61%). The proportion of colonies hosting >50% *Durisdinium trenchii* (D1) differed among lineages, with higher frequencies in L1 (23%) and L3 (33%) than L2 (3%)(Kruskal–Wallis: χ^2^=26.97, p<0.001). Within L1, D1 dominance was more common at HP than CI (p<0.001), with no effect of site in L2 or L3. L2 hosted the most ITS2 DIVs (22, vs 11 in L1 and 10 in L3; Figure S8d) and was the only lineage frequently dominated by C3 (16% of colonies), mainly at HP and CI, or *Breviolum* (12%). In contrast, all but one L1 and L3 colony hosted C1, D1, or both, indicating more narrow algal associations in L1 and L3.

**Figure 3.**
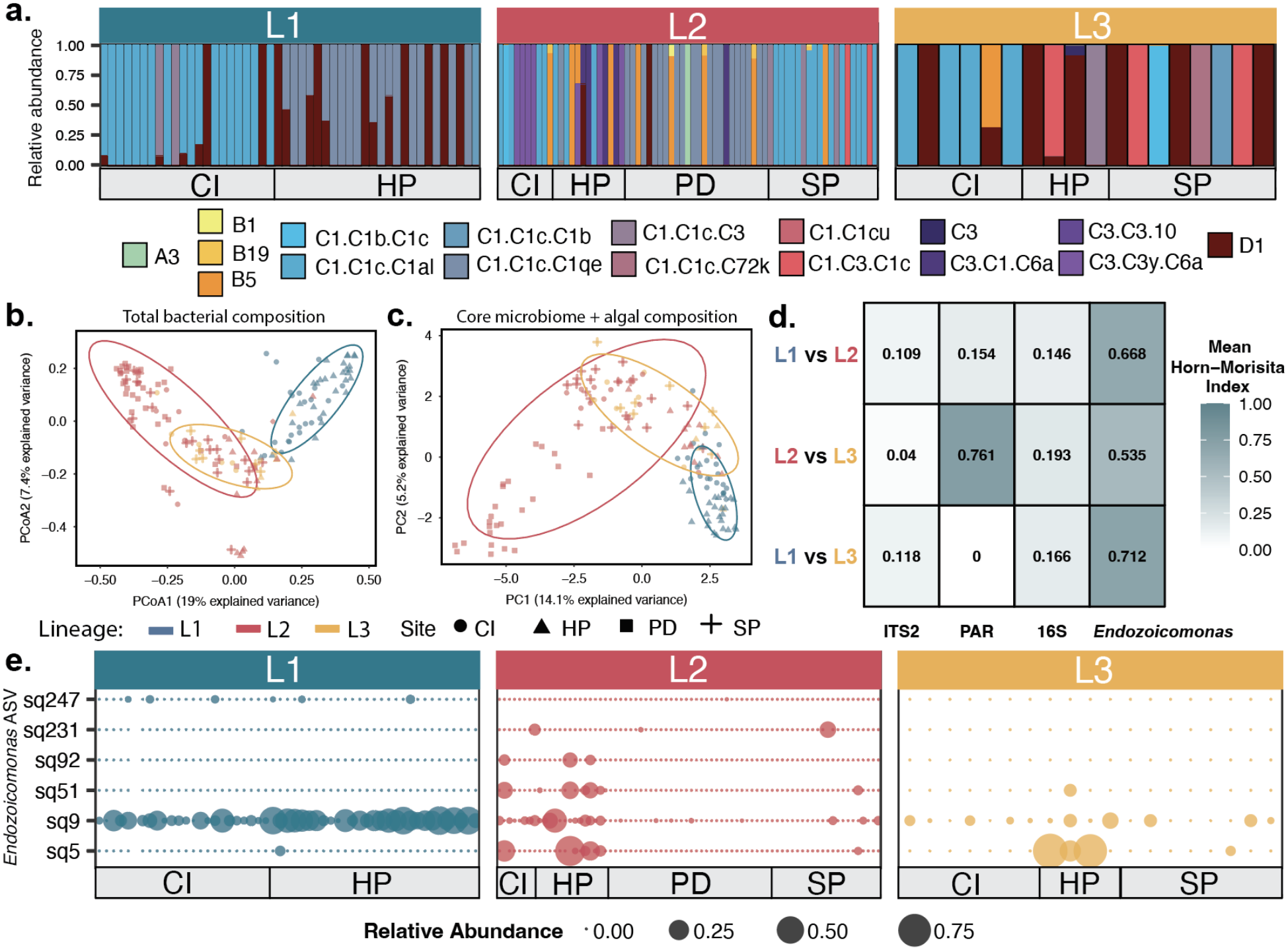
Lineages differ in algal and bacterial symbiont communities and niche overlap. (a) Relative abundances of algal symbiont communities based on SymPortal ITS2 type profiles. Barplots are faceted by lineage, and samples are ordered from shallow–deep within each site (CI=Cristobal Island, HP=Hospital Point, PD=Punta Donato, SP=STRI Point). (b) Bray–Curtis PCoA of bacterial community composition; points are colonies colored by lineage with shapes indicating site, and ellipses show 80% confidence intervals. (c) PCA of Hellinger-transformed data combining core bacterial microbiome and algal symbiont type profiles. (d) Mean Horn–Morisita overlaps between lineage pairs for ITS2 types, light habitat (PAR), 16S taxa, and *Endozoicomonas* ASVs, from 0 (no overlap) to 1 (complete overlap). (e) Relative abundance of *Endozoicomonas* ASVs across colonies, with point size indicating relative abundance and samples ordered as in (a).

Bacterial community composition differed among lineages (PERMANOVA: R^2^=0.156, p=0.001) and sites (R^2^=0.073, p=0.001), with a lineage × site interaction (R^2^=0.034, p=0.001; Figure 3b). Depth-related differences were marginal and only detected in L2 (p=0.053), likely due to L2’s more broad depth distribution. Bacterial species richness was highest in L2 (347 ASVs), followed by L1 (263) and L3 (225; Figure S8e). The core microbiome consisted of 15 genera (Figure S9). L1 had higher abundances of *Endozoicomonas* and Marine Methylotrophic Group 3, L2 frequently hosted MD3−55 and Dyella, which were rare or absent in the other lineages, and L2 and L3 were also more likely to host *Synechococcus*, *Vibrio*, and *Streptococcus* than L1 (Figure S9). When the core microbiome and ITS2 DIVs were analyzed together, a significant interaction was observed between lineage × site (PERMANOVA: R^2^=0.042, p<0.001), with L1 showing more constrained holobiont associations than L2 and L3 (PERMANOVA: R^2^=0.038, p<0.001), and L2’s distinct holobiont composition at PD drove differences among sites (PERMANOVA: R^2^=0.103, p<0.001; Figure 3c). *Endozoicomonas* was abundant at HP and CI, present at low abundances at SP, and rare at PD. L1 had the highest *Endozoicomonas* abundance but almost exclusively hosted a single ASV (sq9), whereas L2 and L3 hosted the greatest *Endozoicomonas* diversity.

### Niche breadth overlap reveals lineage-specific ecological strategies

To test whether lineages differ in light habitat and symbiont associations, we calculated pairwise Horn-Morisita overlap among lineages with values ranging from 0 (no overlap) to 1 (complete overlap) for light habitat (PAR), Symbiodiniaceae ITS2 profiles, bacterial communities (16S ASVs), and *Endozoicomonas* ASVs (Figure 3d). For light habitat, colonies were assigned to low (119–615), mid (616–1067), or high (1068–1546 μmol photons m^−2^ s^−1^) PAR bins defined as tertiles of modelled PAR across all colonies. Overlap was calculated for colonies using PAR (n=159), ITS2 (n=135), and 16S (n=147) data. L1 and L3 had no overlap in light habitat (Horn–Morisita=0), indicating that these specialists occupy distinct irradiance environments despite occurring at the same sites, whereas L2 and L3 overlapped strongly (0.761). In contrast, ITS2 overlap was low for all pairs (L1 vs L2=0.109, L1 vs L3=0.118), and the lowest between L2 and L3 (L2 vs L3=0.040), so the two lineages with the most similar light habitats hosted the most distinct algal symbionts. Bacterial overlap was moderate and consistent across pairs (L1 vs L2=0.146, L1 vs L3=0.166, L2 vs L3=0.193; Figure 3d). *Endozoicomonas* overlap was highest between lineages L1 and L3 (0.712), followed by L1 and L2 (0.668), and L2 and L3 (0.535; Figure 3d), reflecting shared ASVs at different abundances.

### Genetic diversity and demographic histories

Historical effective population size (N_e_) inferred from site frequency spectra using Stairway Plot (mutation rate 2×10^−^⁸; 5-year generation time)^33^ showed distinct temporal trends between lineages, although overlapping 95% confidence intervals suggest these differences are not significant (Figure 4a; Figure S10). L3 had the highest N_e_ through most of the inferred history, increasing until ~250KYA before declining toward the present. L1 and L2 showed similar, but generally lower trajectories, with peaks near 250KYA and troughs near 90KYA. Contemporary N_e_ was higher in L3 (4.4×10^5^) relative to L1 (3.7×10^5^) and L2 (3.8×10^5^; Table 1). Genome-wide nucleotide diversity (**π**) was highest in L3 (p<0.001), and expected heterozygosity (H_e_) was higher than in L1 (p<0.001) and L2 (p<0.001), and higher in L2 than L1 (p=0.01; Table 1).

**Figure 4.**
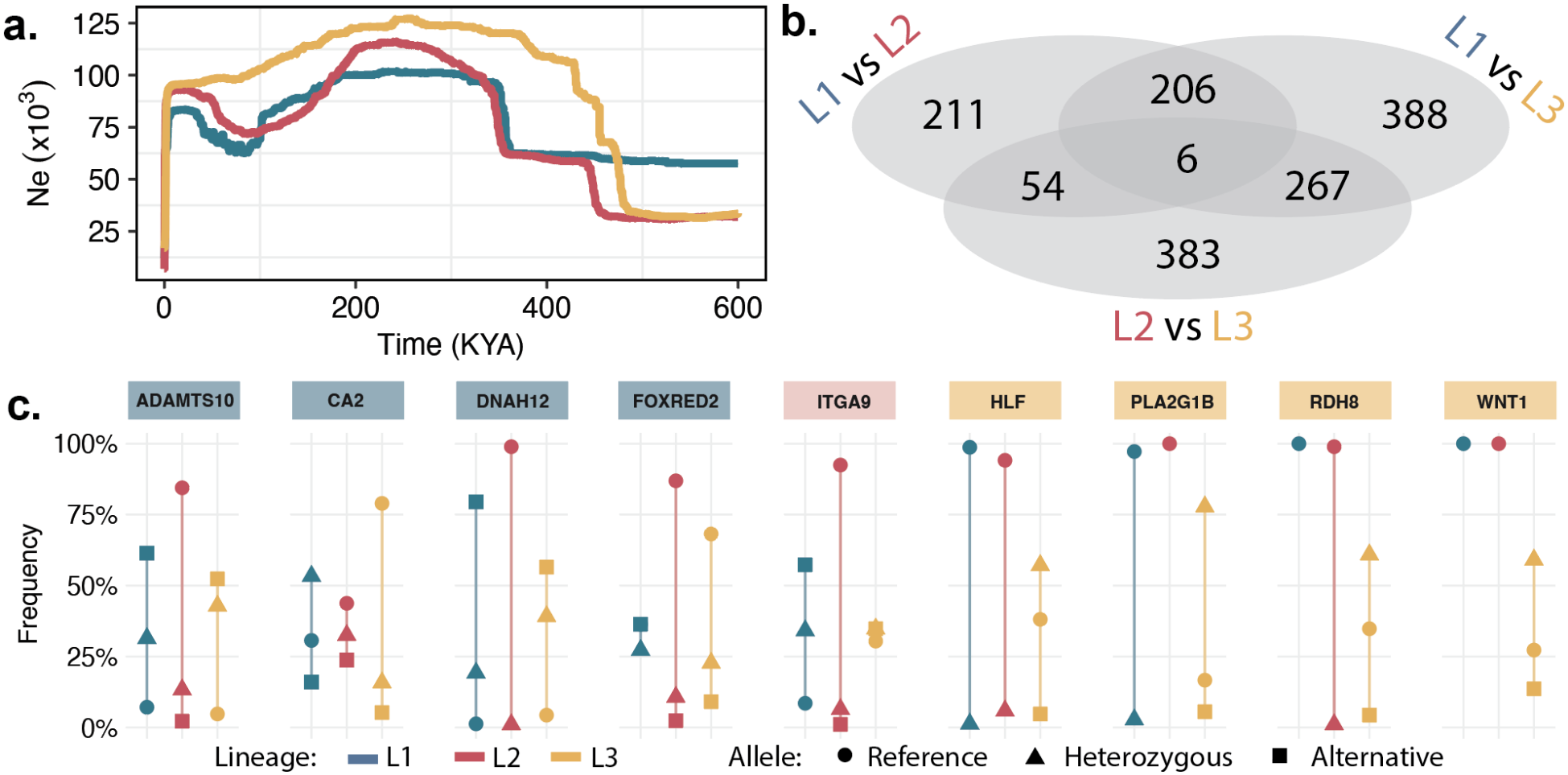
Demographic histories and outlier loci. (a) Effective population size (N_e_) through time inferred with StairwayPlot2. (b) Venn diagram of outlier single nucleotide polymorphisms (SNPs) identified in each PCAngsd pairwise comparison, with numbers showing SNPs unique to or shared among comparisons. (c) Genotype frequencies (reference homozygote, heterozygote, alternate homozygote) for outlier loci of functional relevance: ADAMTS10 (egg-coat gamete recognition), CA2 (biomineralization), DNAH12 (sperm flagella mobility), FOXRED2 (protein quality control), ITGA9 (sperm-egg fusion), HLF (circadian regulation), PLA2G1B (lipid metabolism), RDH8 (photosensitivity), and WNT1 (developmental patterning). The reference genome derives from an L2 colony. Colored boxes (L1: blue; L2: red; L3: yellow) indicate the lineage from which each gene was a consistent outlier across pairwise comparisons.

### Outlier loci differentiating lineages

PCAngsd-based outlier scans (p<0.01) identified lineage-consistent outlier loci, defined as loci that were outliers in both comparisons involving each lineage (L1: n=206; L2: n=54; L3: n=267; Figure 4b). Six annotated genes had outliers in all three comparisons (SLC25A11, CYP2U1, DYSF, TTLL5, TBCE, NEKL-2; Figure 4b). In L1 (39 annotated/206 total loci), outliers fell in genes for biomineralization (CA2), redox homeostasis (FOXRED2), skeletal patterning, extracellular matrix (ECM), immunity and sperm motility and gamete recognition (STYXL1, DNAH12, ADAMTS10; Figure 4c). In L2 (12 annotated/54 total loci), outliers unique to the lineage included ERCC4 (DNA repair), HMCN1 (ECM adhesion), and ITGA9 (gamete recognition; Figure 4c). In L3 (60 annotated/267 total loci), outliers included RDH8 (photoreception), PLA2G1B (lipid remodeling), HLF (circadian regulation), and NOTCH and Wnt genes involved in developmental patterning (Figure 4c). Most outlier alleles were not fixed, so these are candidate regions of differentiation rather than fixed differences between lineages. Annotated outliers for each lineage are grouped by function in Supplementary File 2.

Between the shallow specialist (L1) and deep specialist (L3), 259 annotated/388 total outlier loci span Wnt signaling and development, environmental sensing and ion channels, energy metabolism and lipid utilization, ciliary and cytoskeletal machinery, and sperm development (*e.g.*, WNT2B, TRPA1, STYXL1). Between L1 and L2, 158 annotated/211 total loci, with outliers in oxygen sensing, transcriptional and post-transcriptional regulation, and TGF-β/BMP and ECM remodeling (e.g., EGLN1, CNOT1/2, BMP1). Between L2 and L3, 206 annotated/383 total loci were outliers in ion and proton homeostasis, mitochondrial and lipid metabolism, sensory signaling, and unique Wnt signaling genes (LRP6, YAP1) different from those in the L1 vs L3 comparison. Development, sensory perception, metabolism, and ciliary function were therefore represented in several comparisons, but through largely distinct genes. All outlier loci and p-values are in Supplementary File 3.

## Discussion

Three *S. siderea* lineages are distributed along an irradiance gradient and maintain divergence consistent with reproductive isolation in sympatry through ecological specialization, holobiont differentiation, and genomic divergence in functionally relevant genes. High F_ST_ values, limited admixture, and lineage-specific outlier loci are consistent with advanced stages of speciation^3^. Although depth covaries with several strong selective forces, including temperature, nutrient availability, and dissolved oxygen, signatures of selection in light-sensing loci implicate irradiance as a key driver of lineage distributions. We identify a high-irradiance specialist (L1) with constrained holobiont associations, a low-irradiance specialist (L3) with distinct sensory and metabolic adaptations, and a generalist (L2) whose broad irradiance distribution is coupled with flexible symbiotic partnerships. Depth and irradiance have been shown to structure cryptic lineages in other coral systems^10,24,25,33,38,39^, but these three lineages offer a rare opportunity to examine divergence across a full irradiance continuum with overlapping distributions. L2 and L3 overlap strongly in light habitat yet differ in symbiont associations and genomic divergence, demonstrating that divergence consistent with reproductive isolation can persist between sympatric cryptic lineages without geographic separation.

The low-irradiance specialist (L3) maintained the highest effective population size (N_e_), heterozygosity, and nucleotide diversity among the three lineages, and its N_e_ has been highest throughout its inferred demographic history, although these differences were not significant. These population genetic patterns are consistent with the deep reef refugium hypothesis, in which deep specialists avoid disturbances such as thermal stress and anthropogenic impacts that can cause population bottlenecks in shallower lineages, allowing genetic variation to accumulate and persist^40,41^. While deep reef refugia typically refer to reefs deeper than 40m, the compressed depth zonation of Almirante Bay^35^ may provide suitable habitat for deep-adapted recruits at comparatively shallow depths. The higher genetic diversity of L3 may also reflect gene flow from unsampled offshore deep-reef populations or, alternatively, intermittent gene flow with L2, which had the lowest differentiation from L3 (F_ST_=0.10). Hybridization has been documented among other cryptic lineage coral complexes, and if L2 and L3 have rare introgression, they could pass adaptive variation between lineages that explain L3’s elevated diversity^42–45^.

Genomic differentiation among lineages was mirrored by variation in holobiont composition and flexibility. L2 hosted the greatest algal richness, suggesting that diverse algal partnerships may enable, or arise as a byproduct of, L2’s generalist strategy. Although symbiont communities were largely associated with sites, there was less overlap between sympatric lineages than between lineages that rarely coexist along an irradiance gradient, suggesting that lineage constrains the diversity of symbiotic partners while the local environment determines which partners are available. These findings are consistent with Baas Becking’s “everything is everywhere, but the environment selects” hypothesis^46^, and holobiont composition matched prior work across sites in Bocas del Toro^34^, although that study was confounded by lineage distributions. However, these patterns contrast *S. siderea* holobiont compositions in the Florida Keys, where composition varies by depth rather than by site^47^. This discrepancy may reflect unresolved cryptic diversity in the Florida Keys^33^ or the compressed depth zonation of Almirante Bay. Bacterial microbiome overlapped among lineages at the same reef, but L1 was distinct because it had the narrowest bacterial niche breadth and high abundances of *Endozoicamonas*, dominated by a single *Endozoicomonas* ASV that is present at lower abundances in L2 and L3. This is unexpected given that L1 is exposed to the most abiotic environmental stressors, and *Endozoicamonas* abundances typically decline under stress^48,49^. L1’s reliance on a single ASV may make it more vulnerable to environmental fluctuations relative to L2 and L3. Whether narrower symbiont associations in L1 reflect stable coevolved partnerships or reduced capacity for symbiont switching under stress remains untested, particularly given evidence that the 2024 Caribbean thermal anomaly shifted *S. siderea* symbiont communities^50^.

Host genomic differentiation supported contrasting ecological strategies among lineages. Candidate outlier loci under divergent selection spanned light sensing, nutrition, symbiont nutrient exchange, skeletal development, acid-base regulation, oxidative stress, and immunity^51–55^, consistent with selection acting across a continuous irradiance gradient. In L1, candidate loci in bicarbonate transport, carbonate chemistry regulation, immunity, oxidative stress, and mitochondrial metabolism reflect the demands of the high irradiance, temperature variation, and wave exposure of shallow reefs. An outlier locus in DMBT1, a mucosal immune gene^56^, also predicts thicker mucous boundary layers in L1. In contrast, L3 candidate loci in photoreception, lipid metabolism, and energy acquisition are consistent with a shift from autotrophy toward heterotrophy with depth^57^. For example, PLA2G1B, which releases fatty acids from phospholipids, supports enhanced heterotrophic feeding capacity in L3^58,59^, and TACR2 may influence symbiont uptake, apoptosis, or autophagy^60^. Together, these loci suggest that adaptation at either end of the irradiance gradient involves different combinations of traits rather than a single mechanism, consistent with patterns observed in other cryptic coral systems^61,62^. Rather than loci associated with environmental extremes, L2 outlier genes reflected regulatory plasticity, including tissue reorganization, repair, and microtubule remodeling, which fits a plasticity-based generalist strategy that future gene expression experiments can test.

Ecological differentiation alone is unlikely to maintain divergence between lineages that coexist, as these lineages have overlapping niches. Therefore, reproductive barriers are likely to contribute to this divergence. We identified outlier loci implicating reproductive divergence through genes involved in gamete function, photoreception, and development. In L1, outliers in STYXL1 and DNAH12, both associated with sperm flagellar function^63^, suggest divergence in sperm locomotion. An L1 outlier in ADAMTS10 may additionally suggest modifications to the egg coat affecting sperm recognition^64^. In L3, outliers in HLF (circadian rhythms) and RDH8 (photoreception) suggest divergence in light-mediated signaling that regulates reproductive timing^52,65–67^. Photoreception in corals involves GPCR-mediated and calcium-dependent responses to irradiance stimuli^52,68^, so divergence in these pathways between high and low irradiance specialists may influence both environmental adaptation and reproductive timing. Outliers in Wnt (WNT1, WNT2B, WNT6, DKK3) and NOTCH (NOTCH2) pathways across lineage comparisons may further indicate postzygotic reproductive barriers affecting hybrid fitness. We cannot distinguish whether these loci reflect reproductive isolation or ecological adaptation unrelated to hybrid fitness, but together they suggest gametic divergence in L1 and L2, spawning asynchrony in L3, and postzygotic developmental barriers between lineages. Direct tests of gamete compatibility, spawning timing, and hybrid fitness are needed to confirm whether these mechanisms contribute to lineage boundaries.

More broadly, divergence consistent with reproductive isolation among *S. siderea* lineages appears to be maintained by the combined action of historical divergence and ongoing ecological processes, with environmental partitioning across an irradiance gradient, holobiont differentiation, and functional genomic divergence reinforcing one another. Direct tests of spawning timing and gamete or hybrid compatibility, range-wide sampling of lineage distributions, whole genome sequencing to resolve additional loci underlying adaptation to light environments, and experimental evaluation of lineage-specific stress responses would clarify whether the same processes generate and maintain cryptic diversity in other reef systems.

## Methods

### Site establishment and sample collection

In May 2022, n=167 *Siderastrea siderea* colonies were sampled at four sites in Almirante Bay in the Bocas del Toro Reef Complex (BTRC), Panamá (MiAmbiente Permit number ARB-909-202a; Figure 1a). An additional n=21 samples were collected in 2023 for a total of N=188 colonies (MiAmbiente Permit number ARB-148-2023; Table S1). Three sites overlapped with previous *S. siderea* research (Cristobal Island (CI; n=59), STRI Point (SP; n=30), Punta Donato (PD; n=36)^34^), and one novel site was added (Hospital Point (HP; n=63)). Each colony was tagged with a numbered aluminum tag to facilitate colony relocation. Depths at the base of each colony were recorded and when possible, colonies were geo-located from the surface using a Garmin global positioning system (GPS). At two of the deeper sites (HP, CI), fewer colonies were geo-located due to visibility challenges. Each colony was photographed using an Olympus Tough TG-6 camera: gross morphology photos included a color and size standard and triplicate corallite morphology macro photos were taken with a 16mm diameter circle size standard. Tissue samples (~1 cm^2^) were collected from a healthy portion in the center of the colony, immediately preserved in 100% EtOH underwater, and shipped to Boston University where they were stored at −80°C until processing.

Shallow (1-4 m) and deep (5-11 m) temperature profiles were collected on reefs using HOBO temperature loggers (TidbiT MX2203, Onset, MA, USA) affixed on reef substrate at the base of a tagged colony. Shallow and deep loggers were deployed at each site with the exception of PD, where no deep reef exists. Temperature data were recorded every 10 minutes from May 2022 to August 2023 (Table S4). Because the shallow HP logger was lost during the study period, data for this site were integrated from Lucey et al. (2024)^69^. Differences in mean temperature and daily temperature range across sites and depth ranges were evaluated using two-way ANOVAs followed by Tukey’s post hoc tests.

### Light attenuation (K_d_)

In February 2025, photosynthetically active radiation (PAR), or photons (μmol m^−2^ s^−1^) with a wavelength between ~400-700 nm, was measured across the entire reef depth range at each site using a WALZ DIVING-PAM-II (WALZ Photosynthesis Instruments, Effeltrich, Germany). Triplicate dives recording PAR every 0.1-0.2m resulted in six replicate PAR measurements (Table S5). Surface PAR measurements standardized light attenuation to weather conditions as described below.

PAR attenuation with depth was modeled using the exponential decay form of the Lambert–Beer law^70,71^, where downwelling irradiance decreases with depth according to the diffuse attenuation coefficient K_d_:

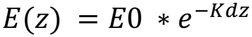

Where E(z) is the PAR value at a given depth, E_0_ is PAR just beneath the water’s surface (z=0), and K_d_(m^−1^) is the diffuse attenuation coefficient of PAR. K_d_ values from each dive were compared across sites using a one-way ANOVA. Mean K_d_ values from each site were used to simulate PAR for every z of 0.1m from 0-15m at each site according to common PAR intensities on a clear and sunny day (E_0_ is 1800 μmol m^−2^ s^−1^). Cryptic lineage distributions along a PAR gradient were visualized using density plots.

### Host lineage characterization using 2bRAD sequencing

DNA was extracted using the Invitrogen RNAqueous kit (Thermo Scientific). DNA quality was confirmed via 1% agarose gel visualization and quantities were estimated with a DeNovix DS-11+ Spectrophotometer (DeNovix, Delaware, USA). DNA (50-100ng) was normalized using a Qubit dsDNA High Sensitivity kit (Thermo Scientific) and 2bRAD sequencing (2bRADseq) libraries were prepared following Wang et al. (2012)^36^. Successful libraries (n=178/188) were pooled and sequenced across two lanes of Illumina HiSeq 2500 (single-end 50 bp) at the Tufts University Core Facility (TUCF). 2bRAD data from Aichelman et al. (2025)^34^ were integrated to determine lineage identification, and a sample from the Florida individual used to make the Aquatic Symbiosis Project reference genome was included in this lane to confirm reference lineage^37^. Technical replicates from both sequencing lanes (Lane 1: n=3 pairs; Lane 2: n=5 pairs) and n=12 samples from Aichelman et al. (2025)^34^ were resequenced as technical replicates to confirm lineage, clone identification, absence of batch effects, and lineage identification of the reference genome (Figure S1b). Library sizes, sequencing batch, and mapping rates for each sample can be found in Supplementary File 4.

Demultiplexing and bioinformatic processing of raw 2bRADseq data followed an established pipeline https://github.com/z0on/2bRAD_denovo. Briefly, cutadapt trimmed reads with Phred quality scores <15 and removed reads <25 bp in length^72^. Symbiodinaceae contamination was removed by mapping data to a concatenated genome of four algal symbiont genera: *Symbiodinium microadriaticum*^73^, *Breviolum minutum*^74^, *Cladocopium goreaui*^75^, and *Durusdinium trenchii*^76^ using Bowtie2 v2.5.1^77^ with default parameters. Quality filtered reads were sorted, and non-uniquely mapped reads were removed using a custom perl script (uniquerOne.pl), resulting in filtered sample libraries with a mean read count of 718k ± 566k standard deviation (SD). Bowtie2 v2.5.1 mapped reads to the *S. siderea* reference genome (Aquatic Symbiosis Project^78^) using default parameters, yielding a mean alignment rate of 86.9 ± 14.9% SD.

2bRAD data were analyzed using five different filter criteria in ANGSD v0.935^79^, and specific filters, sample sizes, and single nucleotide polymorphism (SNP) counts for each dataset can be found in Figure S11. Clones were identified with genotype likelihood estimates calculated in Dataset 1a (15,385 SNPs) using standard ANGSD filtering. A hierarchical clustering tree (hclust) was constructed from pairwise identity by state (IBS) values, which led to removal of n=7 samples with insufficient sequencing quality. Technical replicates identified n=16 clone pairs using a replicate similarity height cut-off of 0.15 (Figure S1a). Clonemate(s) with the lowest read counts were removed from further analysis. After removal of clones (n=17), technical replicates (n=30, including technical replicates from Aichelman et al. 2025 (n=10) and this study (n=20)), and low quality samples (n=7; Table S3), Dataset 1b (5,551 SNPs) determined lineage identification using Aichelman et al. (2025)^34^ designations. Using a cut-off height of 0.27 on the hierarchical clustering dendrogram (Figure S1c), we identified three genetic lineages, hereby referred to as lineages (L) L1, L2, and L3.

Population structure analyses on N=204 samples (n=45 from Aichelman et al. (2025); n=159 from this study) used Dataset 2 (3,555 SNPs, included linkage disequilibrium (LD) pruning with ngsLD^80^). Pairwise IBS values were used for principal coordinate analysis (PCoA) using a null model with the capscale function in *vegan* v2.6.8^81^. PCoA showed three distinct clusters, and Euclidean distance between clusters was tested using adonis2. Sample ancestry was determined using NgsAdmix v1.3.0, revealing high admixture (77.2% L1, 22.8% L2) of one L1 sample from HP, which was removed from further analysis. The remaining analyses (Datasets 3-5) were completed with N=203 samples (L1: n=83, L2: n=97, L3: n=24).

Dataset 3a, which included linked loci and ANGSD filters that do not distort allele frequency (361,525 SNPs), was used to calculate expected heterozygosity based on per-site, per-individual genotype likelihoods. Estimates were compared across lineages using Welch two-sample t-tests. To reconstruct demographic history of lineage effective population sizes (N_e_), a one-dimensional site frequency spectra (SFS) was applied in StairwayPlot v2^82^. Unfolded SFSs were generated for each lineage separately using the realSFS function in ANGSD (Dataset 3b; L1=388,831 SNPs; L2=389,995 SNPs; L3=381,573 SNPs). To reduce overfitting, Stairway Plot was parameterized using four breakpoint values corresponding to (2N−2)/4, (2N−2)/2, (2N−2)×3/4, and 2N−2, where N is the number of sampled individuals in each lineage. Median N_e_ and 95% pseudo-confidence intervals were calculated from 200 bootstrap replicates using a mutation rate of 2×10^−8^ ^83^ and a 5 year generation time^33^. Dataset 3b was also used to estimate genetic divergence. For each pairwise comparison between lineages, realSFS generated 2D-SFS and weighted global F_ST_s were calculated. For each lineage, thetaStat calculated sliding window theta, with 10,000bp windows and 2,500bp steps. Nucleotide diversity (π) was calculated per SNP site, and observed N_e_ was calculated as N_e_=π/4μ, where μ was estimated as 2×10^−8^ ^83^. Differences in genome-wide π were analyzed with a Kruskal-Wallis test followed by a Dunn post-hoc analysis.

Pairwise relatedness (R_ab_) between individuals within each lineage was calculated in ngsRelate v2^84^ with Dataset 4 using genotype likelihoods from ANGSD. Each lineage was run separately, and SNPs were pruned for LD, highly heterozygous sites were removed, and rare SNPs were retained (Dataset 4: L1=9,344 SNPs; L2=13,442 SNPs; L3=10,722 SNPs). R_ab_ values were compared across lineages using a Kruskal-Wallis analysis, and related individuals were characterized by R_ab_ values where first-degree relatives (siblings, parents)=0.5, second-degree relatives (cousins, grandparents)=0.25, and third-degree relatives (second cousins, great-grandparents)=0.125. Each lineage was characterized by the following R_ab_ ranges: first-degree relatives (siblings, parents) > 0.37, second-degree relatives (cousins, grandparents)=0.1875-0.375, and third-degree relatives (second cousins, great-grandparents)=0.09375-0.1875. Inbreeding coefficients calculated in ngsRelate were compared across lineages using a Kruskal-Wallis test.

Outlier loci were identified between all lineage pairs using pcadapt in pcangsd v1.36.4^85^ using SNP datasets that included linked sites (Dataset 5: L1/L2=891,071 SNPs; L1/L3=866,540 SNPs; L2/L3=869,341 SNPs). Outliers with an F_ST_ p-value of < 0.01 were retained for functional gene analysis, where lists of genes of interest between all lineage pairs were derived by extracting any annotated gene with at least one outlier SNP site. Differences in allele frequencies based on genotype likelihoods for outlier genes were visualized using ggplot2.

### Lineages distributed along a depth/light gradient

Depth and light distributions of *S. siderea* lineages were analyzed after excluding samples from Aichelman et al. (2025) for which depth data were unavailable. Retained samples with lineage identification, site, depth, and modelled PAR data (N=159) were fit to a linear mixed model using lme4^86^ with site as a random effect to assess whether depth or light was a stronger predictor of lineage: lmer(depth ~ lineage + (1|site)) and lmer(light ~ lineage + (1|site). Marginal R^2^ values were compared between depth and light models using performance v0.15.2^87^.

### Symbiont community characterization

To characterize Symbiodiniaceae communities, DNA extracts from all tagged colonies from May 2022 (n=167) were used to generate ITS2 gene sequencing libraries using polymerase chain reaction (PCR) with SYM_VAR_5.8S2/SYM_VAR_REV primers following Hume et al. (2019)^88^. Resulting amplicons were cleaned using a GeneJET PCR Purification Kit (Thermo Scientific) and samples were uniquely dual indexed, pooled in equimolar concentrations, and gel extracted. N=135/167 ITS2 samples were successfully barcoded and pooled. Bacterial microbiome communities were characterized using gene sequencing of the 16S region of ribosomal RNA gene using Hyb515F and Hyb806R primers to target the V4 gene region^89,90^. 16S PCR amplicons were cleaned, dual indexed, and pooled as described above. All libraries were constructed using modified barcodes following Baumann et al. (2018)^91^. N=147/167 16S samples were successfully barcoded and pooled. ITS2 and 16S PCR negative controls yielded no visible bands, but bacterial negative controls (N=14; n=3 from Lane 1, n=11 from Lane 2) were included in the 16S sequencing pool to conduct thorough decontamination downstream. Two final pools containing a 3:1, 16S:ITS2 library were sequenced at TUCF on two lanes of an Illumina MiSeq (250 bp, paired-end), and data are available through National Center for Biotechnology Information’s Short Read Archive within BioProject ID PRJNA1365718^50^.

A total of 8.2 million sequences were generated and split by locus (ITS2/16S). Raw ITS2 files were submitted to SymPortal^88^ to identify ITS2 type profiles, which resulted in 38 defining intragenomic variants (DIVs) of putative Symbiodiniaceae taxa. Symbiont communities were compared across lineages and sites in phyloseq v.1.54.0^92^ using barplots of relative ITS2 DIV abundances. ITS2 DIVs were collapsed to facilitate interpretation prior to visualization by collapsing clades A, B, and D to the first level and clade C to the third level of taxonomic resolution (see barplot including all DIVs in Figure S7). Differences in dominant DIVs were analyzed with cumulative link mixed models (clmm). A null model was generated with site as a random effect, a second model with lineage as a fixed effect and site as a random effect, a third included depth as a fixed effect and site as a random effect, and a full model included an interaction between lineage and depth with site as a random effect. The function anova.clmm in ordinal v2025.12.29 was used for model selection and Anova.clmm in rcompanion v2.5.2 assessed effect sizes. The effect of site on dominant DIVs within each lineage was tested with a cumulative linked model (clm) in anova.clmm with depth as a random effect. ITS2 DIVs were summarized into dominant types (C1, C3, D, and B) to calculate proportions of individuals hosting >50% of a specific symbiont type within each lineage, which were compared using a Kruskal-Wallis test followed by a Dunn post-hoc analysis.

Raw 16S data were quality filtered and analyzed using dada2 v.1.24.0^93^. Sequences were assigned to taxonomy using the SILVA database v.138.1^94^, and all mitochondrial, chloroplast, and non-bacterial contaminants were removed using phyloseq. Taxa identified in negative controls were removed using decontam v.1.16.0^95^. Shannon diversity, Simpson index, evenness, and species richness of decontaminated 16S communities (12,381 taxa) were calculated and differences across lineages, sites, depth, and an interaction between lineage and site was tested using an ANOVA (Figure S12). Underrepresented OTUs (372 taxa; represented in <2% of samples) were then removed from decontaminated samples using the purgeOutliers function of MCMC.OTU v1.0.10^96^. Bray-Curtis distances were calculated based on this trimmed dataset using betadisper in vegan, and differences in bacterial communities were tested using a PERMANOVA with fixed effects of lineage, depth, site, and an interaction between lineage and site. Differences in bacterial communities within each lineage across sites were evaluated using a PERMANOVA with fixed effects of site and depth. Barplots of relative 16S community abundance were generated from the core microbiome, defined as OTUs represented in >1% relative abundance in >10% of the samples using the ‘core’ function of the microbiome package v.1.18.0^97^. One sample from L2 and one sample from L3 had no reads within the core microbiome and were removed from core analyses.

To analyze composite symbiont community structure across lineages and sites, core microbiome OTU and ITS2 DIV relative abundances were Hellinger transformed and merged into a single dataset. Differences were tested using a PERMANOVA with fixed effects of lineage, depth, and site and visualized as a PCA using the prcomp function of the vegan package. *Endozoicomonas* communities were visualized using relative abundances of all *Endozoicomonas* OTUs in a bubble plot from ggplot2.

### Niche breadth analysis

Niche breadth was calculated for four niche dimensions: (1) ITS2 symbiont, (2) bacterial genus, (3) *Endozoicomonas* ASV, and (4) light habitat following Burgess et al. (2024)^24^. For light habitat, breadth was calculated at the site level using the proportion of samples from each lineage occurring in each of three light categories based on modelled irradiance tertiles across all colonies (low PAR: 119–615, mid PAR: 616–1067, or high PAR 1068–1546 μmol photons m^−2^ s^−1^). Colony-specific PAR was estimated across the depth gradient using mean K_d_ values for each site (Figure S5; Figure 2). Samples lacking depth information were excluded from niche breadth analyses. Niche breadth of 16S communities was analyzed with the decontaminated 16S dataset (n=372 unique bacterial OTUs), and niche breadth was calculated per colony using OTU relative abundances. Symbiodiniaceae niche breadth was characterized using colony-level relative abundances of sequences from the SymPortal ITS2 type profiles (n=38 DIVs).

Niche breadth was quantified using Levins’ niche breadth index^98^:

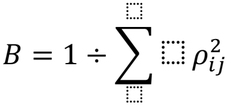

where B_j_ is the niche breadth of a single colony (j), p_ij_ is the proportion of colony (j) associated with resource (i) (ITS2 DIV, bacterial genus, or light habitat). Niche breadth was standardized to a scale of 0 to 1 using:

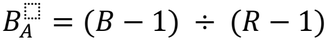

where (R) is the total number of resources (DIVs, OTUs, or light ranges), and 0 indicates specialization on a single resource and 1 indicates equal use of all resources. Summary statistics of B_A_ were calculated among colonies within each lineage, and lineages were compared using Kruskal-Wallis tests followed by a Dunn post-hoc analysis (Figure S8).

Niche overlap among cryptic lineages was quantified using the Horn-Morisita index^99^:

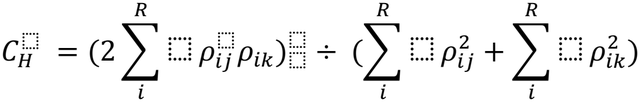

where (p_ij_) and (p_ik_) are the proportions of resource (i) used by lineages (j) and (k), respectively. Values range from 0 (no overlap) to 1 (complete overlap). For ITS2 and bacterial communities, overlap was calculated by comparing the resource proportion of each sample from lineage (j) with every sample from lineage (k), generating distributions of pairwise overlap values for each lineage pair. For light habitat, overlap was calculated at the site level by comparing the proportional occupancy of light zones among co-occurring lineages. Niche dimension overlaps were visualized among lineages in a heatmap and compared using Kruskal-Wallis tests followed by a Dunn post-hoc analysis.

### Polyp density

Polyp density was quantified from macro photographs containing a 16 mm scale standard. Because scale standards were included only in 2022 photographs, data from Aichelman et al. (2025) and colonies sampled in 2023 were excluded. Polyps per unit area within a standardized 16 mm diameter circle were measured for n=149 lineage-identified colonies collected in 2022, excluding clones and samples of insufficient sequencing quality for lineage assignment. Differences in polyp density among lineages and across irradiance values from Figure 2b were tested using a linear mixed model, with site included as a random effect.

## Acknowledgements

We express deep gratitude to Plinio Gondola and Urania Gonzalez at the Smithsonian Tropical Research Institute’s (STRI) Bocas del Toro Research Station, and Lil Camacho at the STRI permitting office, Dr. Edgardo Muñoz, and Mi Ambiente who have made this research possible. We also acknowledge Angela Xia for early image processing.

## Funding

This work is supported by National Science Foundation (NSF) BIO-OCE 2402528 to SWD, Boston University (BU)’s URBAN program funds originally supported by NSF NRT DGE 1735087 to AS and MVI, NSF GRFP to MVI, a BU Marine Program Warren McLeod Graduate Fellowship to MVI, BU’s Undergraduate Research Opportunities Program (UROP) to AMH and AN, STRI funds to DIK, BU Startup funds to SWD, and a BU Microbiome Initiative Fellowship to CBB. Research reported in this publication was supported by the National Institute of General Medical Sciences of the National Institutes of Health under award number T32GM150533 to RN. The content is solely the responsibility of the authors and does not necessarily represent the official views of the National Institutes of Health.

## Data availability

All scripts, bioinformatic pipelines, and raw environmental data can be found at https://github.com/allyswank/CrypticLineages_S.Siderea. Raw sequences from coral hosts will be deposited on NCBI after manuscript acceptance, and ITS2 and 16S symbiont data are available through NCBI’s SRA within BioProject ID PRJNA1365718.

## Notes

https://github.com/allyswank/CrypticLineages_S.Siderea

### Competing Interest Statement

The authors have declared no competing interest.

