## Supplementary Material for "Irradiance-driven evolution of cryptic coral lineages"

**Table S1**: Collection site details and sample collection metadata. PD=Punta Donato; SP=STRI Point; HP=Hospital Point; CI=Cristobal Island.

| Site | GPS (Lat, Long) | Number of samples | Depth range (m) | Depth mean (m) |
| --- | --- | --- | --- | --- |
| PD | 9.33277309, -82.21761 | 36 | 2.4-4.3 | 2.8 |
| SP | 9.3482626, -82.262515 | 30 | 2.1-8.5 | 5.1 |
| HP | 9.26884934, -82.242258 | 56 | 0.6-11.0 | 3.9 |
| CI | 9.26827074, -82.242281 | 59 | 0.9-12.2 | 4.9 |

**Table S2**. Sample sizes of lineages and number of clones collected at each site.

| Site | Lineage | Sample Size | Clones |
| --- | --- | --- | --- |
| CI | 1 | 29 | 4 |
| CI | 2 | 20 | 2 |
| CI | 3 | 10 | 2 |
| HP | 1 | 38 | 11 |
| HP | 2 | 15 | 1 |
| HP | 3 | 6 | 2 |
| PD | 2 | 35 | 5 |
| PD | 3 | 1 | 0 |
| SP | 2 | 24 | 0 |
| SP | 3 | 8 | 0 |

**Table S3**. Sample sizes after filtering clones, technical replicates, and low quality samples from the present study and Aichelman et al. (2025).

| | Including Clones and Tech Reps | No Tech Reps | No Clones |
| --- | --- | --- | --- |
| Present Study (depth data included) | 185 | 170 | 159 |
| Aichelman et al. (2025) | 73 | 51 | 45 |
| Removed Low Quality Sequencing | -7 | | |
| Total | 251 | 221 | 204 |

**Table S4**. *In situ* temperature data from September 2022 through August 2023 for all collection sites. Data from HP shallow were pulled from Lucey et al. (2024).

| Site | Depth Range | Depth (m) | Mean Temperature (°C) | Mean Daily Range (°C) |
| --- | --- | --- | --- | --- |
| SP | Shallow | 3.7 | 29.2 | 0.72 |
| HP | Shallow | 3.0 | 29.5 | 0.70 |
| CI | Shallow | 0.9 | 29.8 | 1.31 |
| PD | Shallow | 2.7 | 30.2 | 1.05 |
| SP | Deep | 7.3 | 29.4 | 0.56 |
| HP | Deep | 10.4 | 29.5 | 0.40 |
| CI | Deep | 11.0 | 29.5 | 0.46 |
| PD | Deep | N/A | - | - |

**Table S5**. $K_d$ dive minimum and maximum depths (m) and number of data points collected at each site for exponential decay models. Data points were collected every ~0.5m across 6 dive replicates at each site.

| Site | Min Depth | Max Depth | # Points |
| --- | --- | --- | --- |
| CI | -0.1 | 14.7 | 578 |
| HP | -0.1 | 14 | 345 |
| PD | -0.1 | 6.2 | 216 |
| SP | -0.1 | 15.8 | 550 |

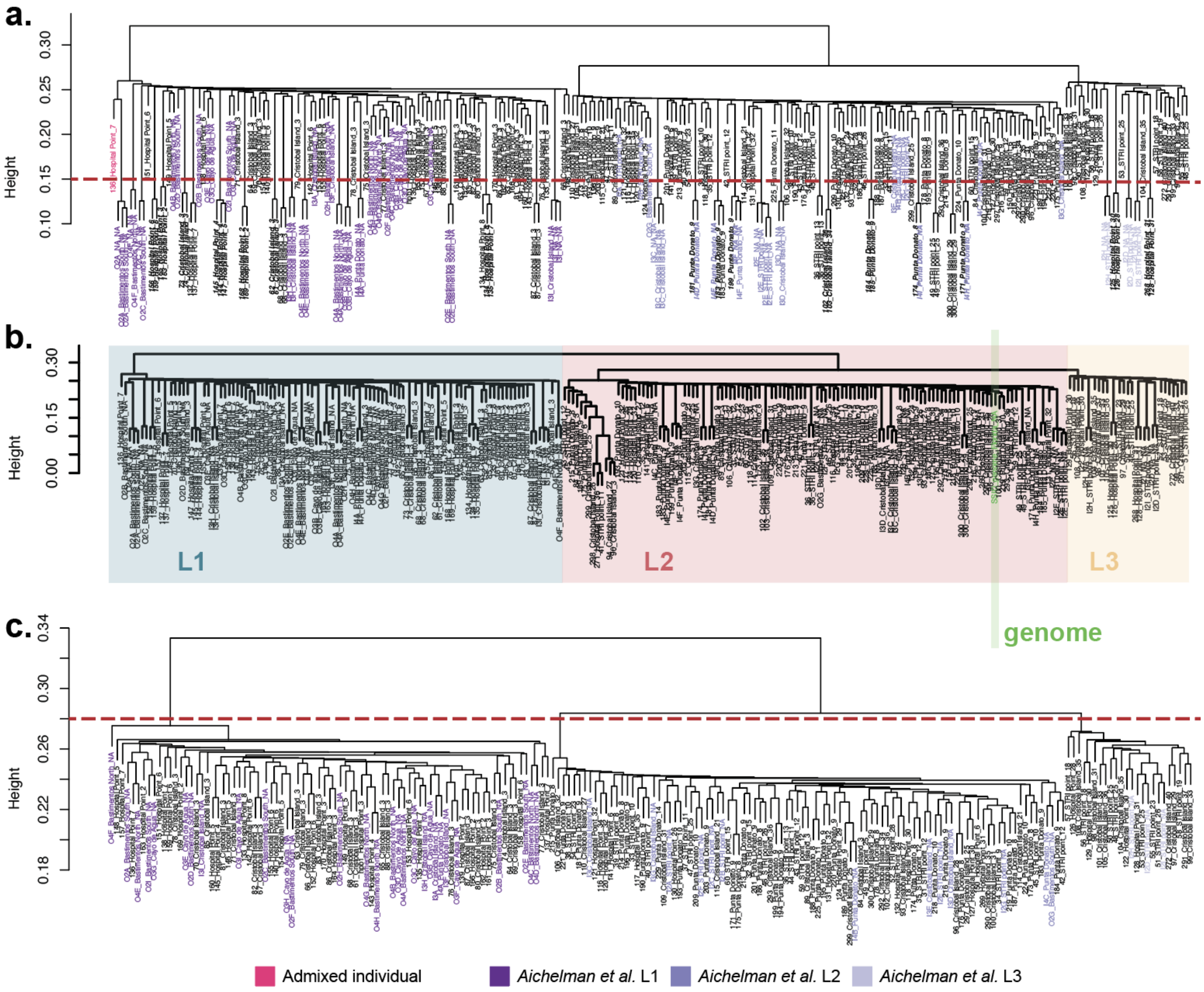



**Figure S1. Hierarchical clustering identifies clones and three lineages. (a)** Hierarchical clustering tree of pairwise identity-by-state (IBS) distances showing technical replicates and clones. The red dotted line marks the similarity cut height (0.15) used for clone identification. Clones are in bold and italics. Branch labels are “SampleID_Site_Depth”. Purple text marks samples from Aichelman et al. (2025), and pink text marks the admixed individual removed from later analyses. **(b)** Hierarchical clustering tree showing that the Aquatic Symbiosis Project reference genome sample colored in green belongs to L2. **(c)** Hierarchical clustering tree of linkage pruned SNPs after removal of technical replicates, clones, and one admixed individual. The red dotted line (0.28) marks the cutoff separating lineages L1 to L3.

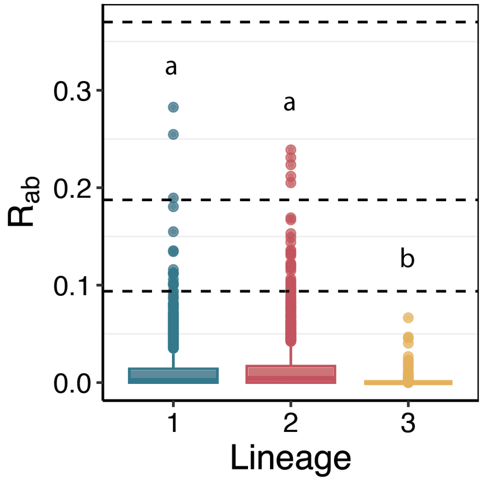


**Figure S2. Relatedness within lineages was minimal.** Pairwise relatedness ($R_{ab}$) among colonies within each lineage. Dotted lines mark the ranges for first-degree (>0.37), second-degree (0.1875 to 0.375), and third-degree (0.09375 to 0.1875) relatives. Letters indicate significant differences ($p<0.05$) between lineages. Relatedness was lower in L3 relative to L1 and L2 (mean $R_{ab}$ for L1=0.010, L2=0.012, L3=0.001; $p<0.001$). No siblings were detected in any lineage. L1 had three second-degree relatives and 15 sets of third-degree relatives. L2 had five second-degree relatives and 32 sets of third-degree relatives. L3 had no related pairs. See Supplementary File 1 for all $R_{ab}$ values.

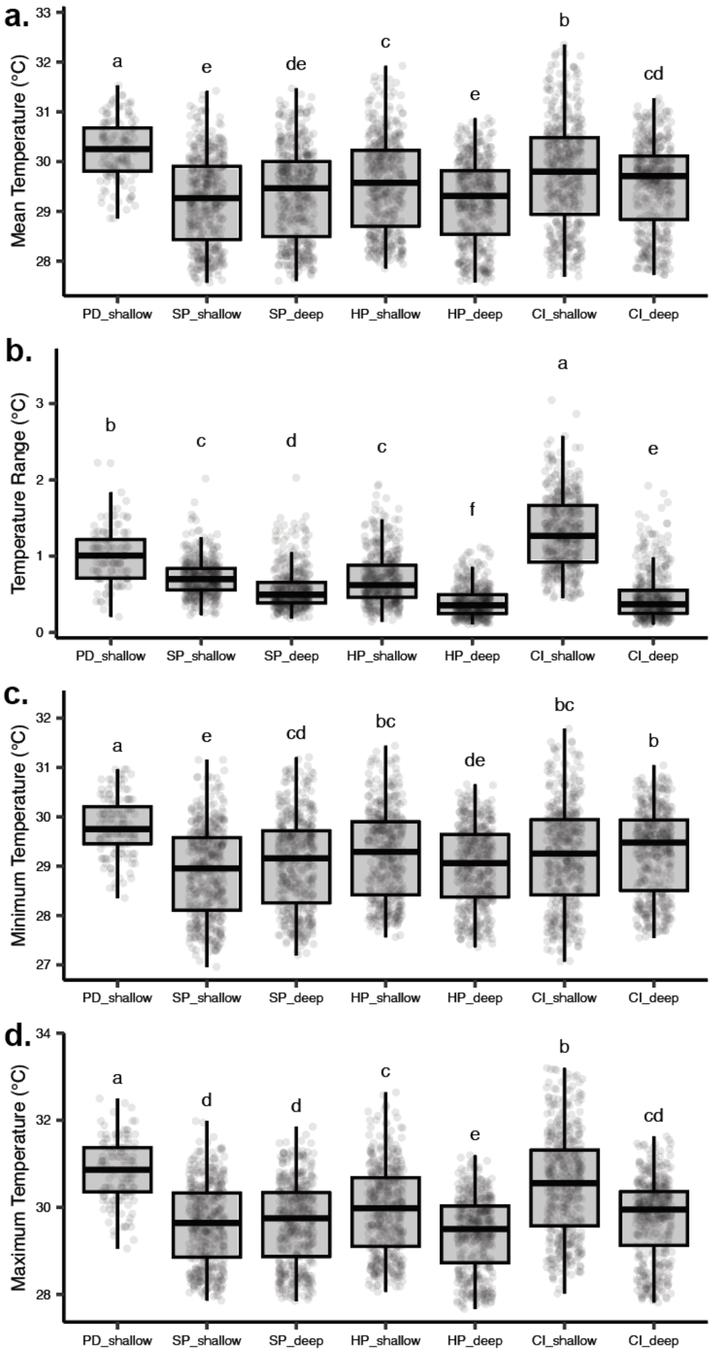


**Figure S3. Shallow sites were warmer and more thermally variable than deep sites. (a)** Daily temperature range, **(b)** temperature minimum, **(c)** temperature minimum (˚C), and **(d)** temperature maximum (˚C) at shallow (1 to 4m) and deep (5 to 11m) locations at each site (PD, SP, HP, CI) from May 2022 to August 2023. PD has no deep reef and therefore no deep logger. HOBO temperature loggers (TidbiT MX2203, Onset, MA, USA) recorded *in situ* temperature data every 10 minutes from May 2022 to August 2023. Letters represent significance ($p<0.05$) between sites. HP shallow data are from Lucey et al. (2024).

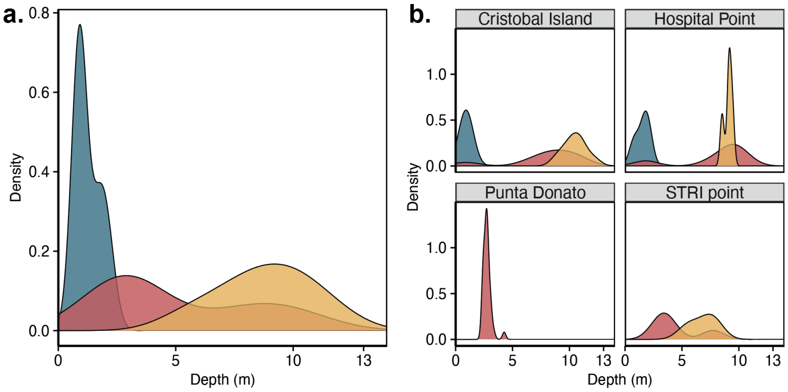


**Figure S4. Depth distributions of lineages across and within sites. (a)** Kernel density estimates of depth (m) for each lineage across all sites. **(b)** Depth distributions within each site.

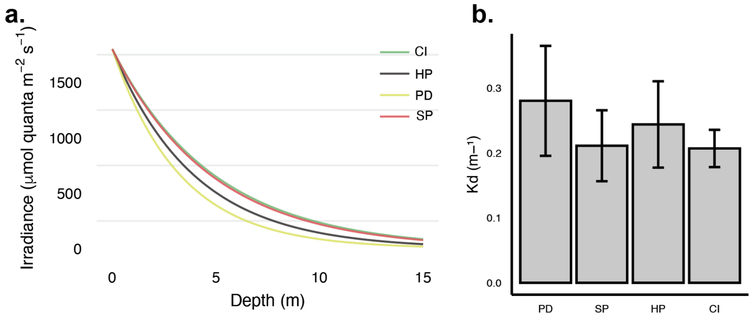


**Figure S5. Light attenuation did not differ among sites. a)** Photosynthetically activated radiation (PAR, µmol photons $m^{-2}$ $s^{-1}$) modelled along the depth gradient at each site (PD, SP, HP, CI) using the mean diffuse attenuation coefficient ($K_d$) values. b) Mean $K_d$ at each site; error bars represent standard deviation between n=6 dives per site.

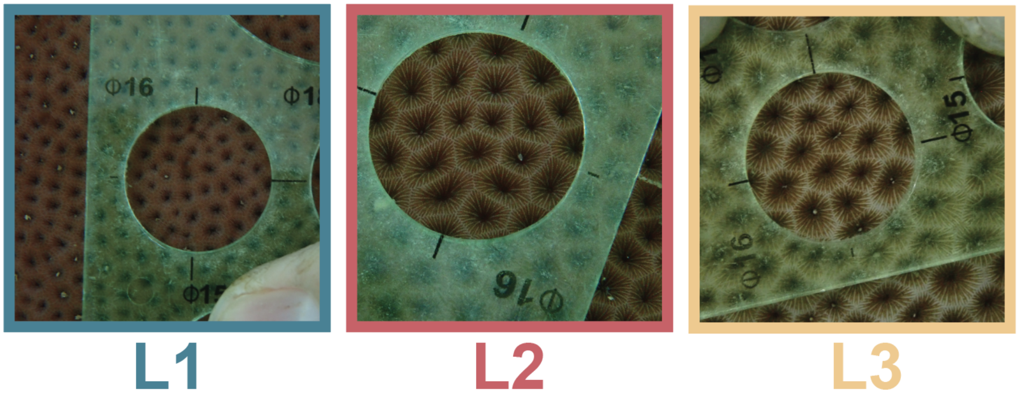


**Figure S6. Polyp density from standardized macro photographs.** Example macro photographs of each lineage (L1, L2, L3) with the 16mm diameter circle used to quantify polyp density. Counts were made for 149 colonies photographed with an Olympus Tough TG-6 camera in 2022.

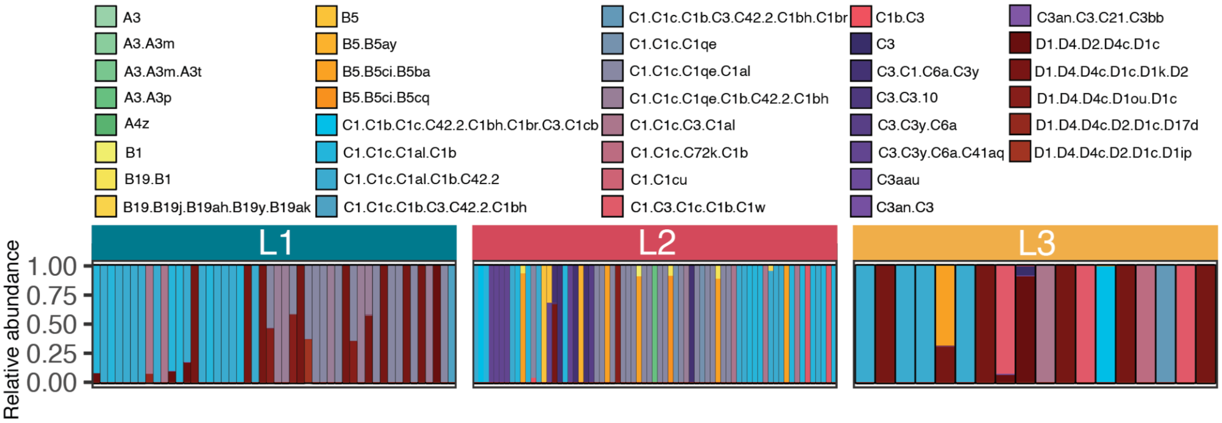



**Figure S7. Algal symbiont diversity across all colonies.** ITS2 type profiles identified from SymPortal detected 38 defining intragenomic variants (DIVs) of putative Symbiodiniaceae taxa. Each bar represents relative DIV abundances per colony. Colonies are faceted by lineage and sorted by site and depth within each lineage. These raw data were used to generate Figure 3a by collapsing ITS2 DIVs belonging to *Symbiodinium* (A), *Breviolum* (B), and *Durusdinium* (D) to the primary DIV level and *Cladocopium* (C) to the third level of taxonomic resolution.

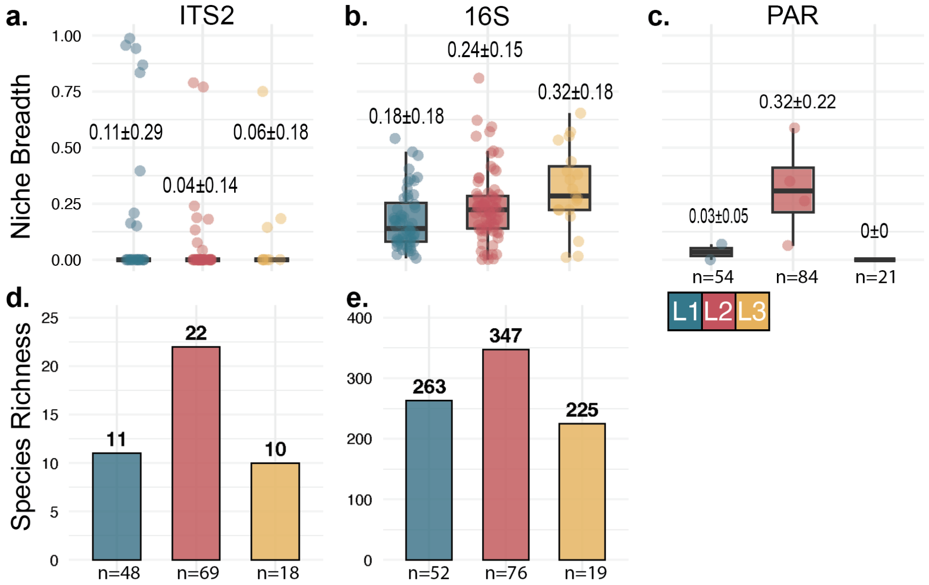



**Figure S8. Algal symbiont niche breadth among lineages.** Standardized Levins’ niche breadth (0, use of a single resource; 1, equal use of all resources; mean ± SD shown) per colony for **(a)** ITS2 algal symbiont DIVs and **(b)** 16S bacterial ASVs, and **(c)** site-level niche breadth across modeled photosynthetically active radiation (PAR) categories for each lineage. Total numbers of **(d)** ITS2 DIVs and **(e)** 16S ASVs detected in each lineage. Sample sizes per lineage for each analysis are defined at the bottom of each column.

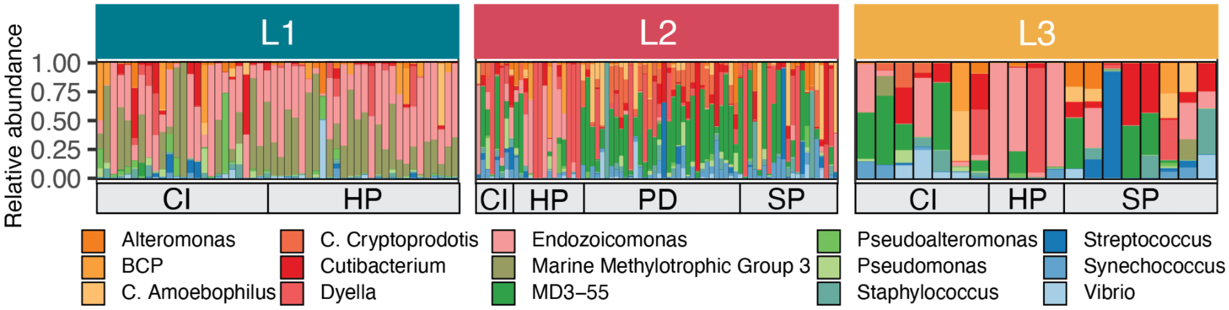


**Figure S9.** Relative abundances of core microbiome taxa across all n=147 16S libraries. Bars represent communities from a unique coral colony sorted by depth within each site. The core microbiome was defined as OTUs represented in >1% relative abundance in >10% of the samples using the ‘core’ function of the *microbiome* package. Abbreviated legend taxa IDs include BCP (Burkholderia-Caballeronia-Paraburkholderia), *C. Amoebophilus* (*Candidatus Amoebophilus*), and *C. Cryptoprodotis* (*Candidatus Cryptoprodotis*).

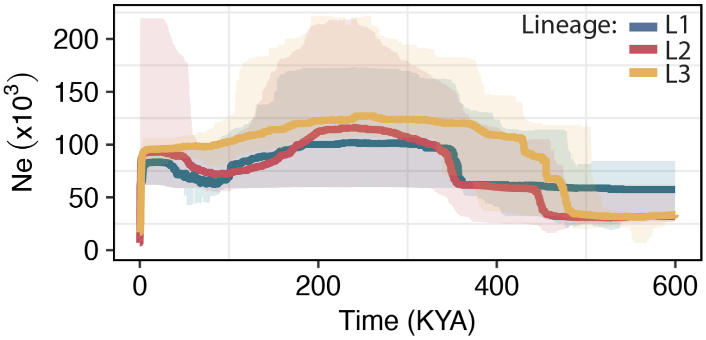


**Figure S10.** Modified from Figure 4a; effective population sizes over time calculated using SFS in StairwayPlotv2 with overlapping 95% confidence intervals, indicating no significant differences in historical demography between lineages.

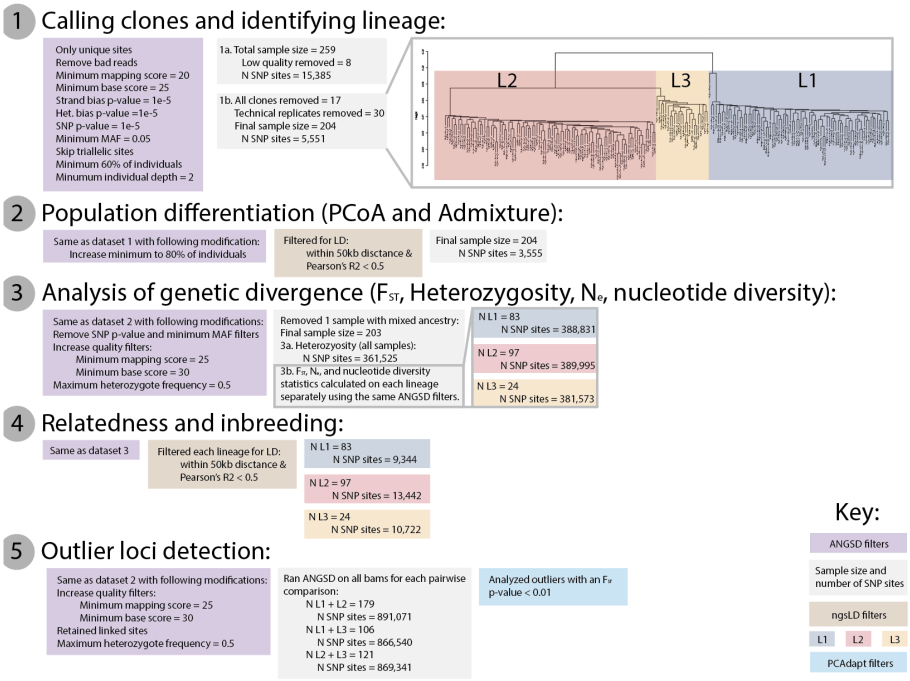


**Figure S11. Datasets and filtering criteria used in each analysis.** Bioinformatic pipeline for 2bRAD data, showing filtering criteria for ANGSD, sample sizes (N), and single nucleotide polymorphism (SNP) counts for each dataset. The inset dendrogram shows lineage assignment and is identical to Figure S1c.

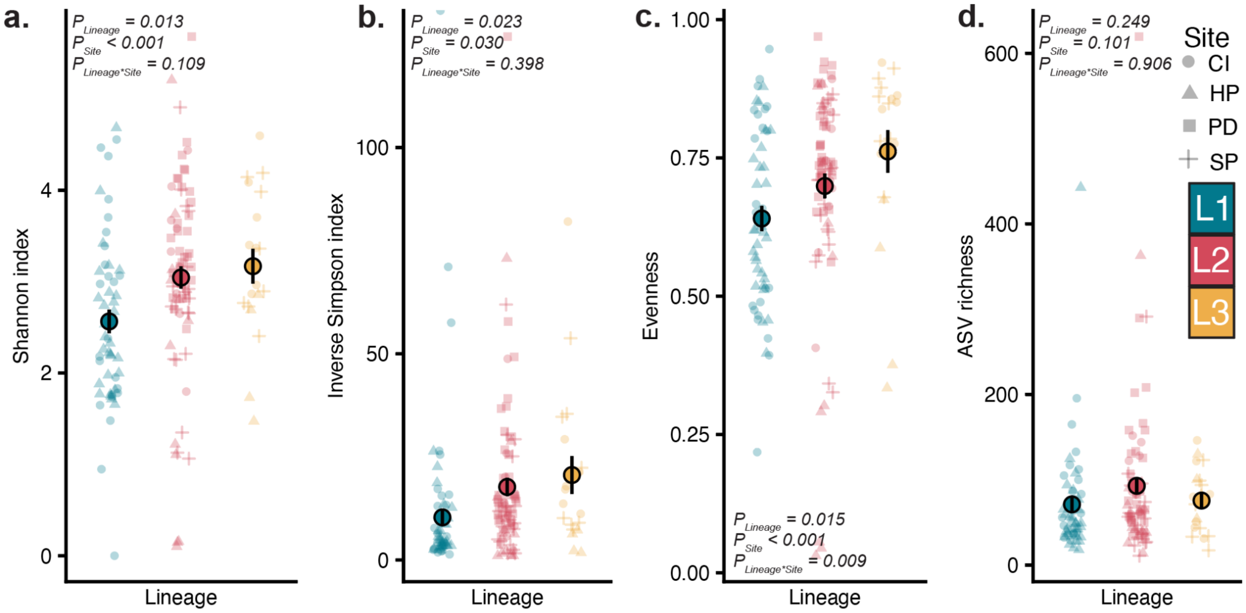


**Figure S12. 16S Bacterial diversity across lineages.** Alpha diversity of bacterial communities: **(a)** Shannon index, **(b)** Inverse Simpson index, **(c)** Evenness, and **(d)** ASV richness. Small points are individual colonies, colored by lineage with shapes indicating site (CI, HP, PD, SP); large outlined points are lineage means and error bars show standard error. Shannon and inverse Simpson diversities were lower in L1 than L2 and L3, whereas richness did not differ among lineages or sites. Evenness also varied among lineages and sites and showed a significant lineage × site interaction.

### Supplementary Results:

#### *Symbiont community diversity*

Shannon and Simpson diversities were lower in L1 than L2 and L3, whereas richness did not differ among lineages or sites (Figure S12). Evenness also varied among lineages and sites and showed a significant lineage × site interaction (Figure S12). Beta dispersion did not differ among lineages ($p=0.268$).

#### *Niche breadth*

ITS2 species richness was highest in L2 (22 ITS2 DIVs), compared to L1 (11) and L3 (10), but within-colony ITS2 niche breadth did not differ significantly among lineages ($\chi^2=1.626$, $p=0.44$; Figure S8a,d). Mean niche breadth was highest in L1 (0.11 ± 0.29 SD), followed by L3 (0.06 ± 0.18) and L2 (0.04 ± 0.14).

Bacterial species richness was highest in L2 (347 OTUs), followed by L1 (263) and L3 (225; Figure S8e). Niche breadth of within-colony bacterial communities differed among lineages ($\chi^2=12.244$, $p=0.002$; Figure S8b). L3 exhibited the greatest niche breadth (0.32 ± 0.18 SD), followed by L2 (0.24 ± 0.15) and L1 (0.18 ± 0.18). Pairwise comparisons showed that L1 had lower bacterial niche breadth than both L2 ($p=0.049$) and L3 ($p=0.003$), whereas L2 and L3 did not differ.

Light habitat niche breadth showed a trend toward differences among lineages, although these differences were not statistically significant, likely due to low site replication ($\chi^2=5.84$, $p=0.054$; Figure S8c). L2 exhibited the broadest habitat niche breadth (0.32 ± 0.22 SD), whereas L3 showed a complete lack of niche breadth (0 ± 0 SD), and L1 showed low habitat breadth (0.03 ± 0.05 SD).
